# From *Drosophila* to Zebrafish: Conserved Maternal Requirements and Vertebrate Innovations of vGAF/ThPOK

**DOI:** 10.64898/2026.12.29.777330

**Authors:** Sonu Yadav, Anil Kumar, Malini Nemalikanti, Divya Tej Sowpati, Rakesh K Mishra

## Abstract

The GAGA factor (GAF), an essential transcriptional pioneer factor in *Drosophila*, is required for chromatin accessibility, nuclear division, and gene regulation during early development. However, the role of vertebrate GAF (vGAF/ThPOK) in early embryonic development remains poorly understood. Here, we generated a homozygous vGAF knockout (vGAF−/−) zebrafish line to investigate its function in early development and transcriptional regulation. In early generations, approximately 90% of embryos from vGAF−/− parents arrested at around 1−2 hours post−fertilization (hpf), showing severe cleavage defects, cellular blebbing, fragile cell junctions, and compromised nuclear integrity with fragmented chromatin. Transcriptomic analysis of defective vGAF−/− embryos revealed extensive gene deregulation, including downregulation of genes controlling chromatin organization, DNA repair, and mitotic cell division, and upregulation of genes involved in ribosome biogenesis, mitochondrial respiratory chain assembly, morphogenesis, neurogenesis, and epigenetic regulation. Although defective embryos misexpressed specific *Hox* genes (*hoxd4a* upregulated and *hoxb2a* downregulated), the remaining embryos that survived early cleavage (vGAF−/− escapees) developed into morphologically normal adults, with no defects in *hoxd* expression domains, body segmentation, pectoral fin structure, or craniofacial skeletal patterning. Reciprocal outcrosses revealed both maternal and paternal contributions, with a predominant maternal requirement for early embryonic viability. Furthermore, parental breeding performance and embryonic survival progressively improved across successive vGAF−/− generations, suggesting transgenerational genetic or epigenetic compensation. Together, our findings establish vGAF as an important regulatory factor required for nuclear integrity, mitotic cleavage, and transcriptomic balance during early zebrafish development, revealing conserved roles in early embryogenesis alongside vertebrate-specific regulatory dynamics.

## Introduction

In *Drosophila*, the *Trithorax-like* (*Trl*) gene encodes the GAGA factor (GAF), which binds GAGA sequence motifs. GAF was initially identified as an activator of the *Ultrabithorax* (*Ubx*) gene (Biggin & Tjian, 1988; Farkas et al., 1994). *Drosophila* homozygous for the *Trl^13C^* mutation show reduced viability, female sterility, and abdominal segment defects. In *Trl^13C^* larvae, the wing and leg imaginal discs are markedly reduced, and the gonads are undetectable. These phenotypes suggest a widespread role for GAF during development (Bejarano & Busturia, 2004; Greenberg & Schedl, 2001). *Trl* is also required for normal homeotic gene expression, including that of *Abd-B,* and *Trl* mutations act as dominant enhancers of position-effect variegation (PEV) (Farkas et al., 1994; Canudas et al., 2005). Genome-wide studies further showed that GAGA motifs are present in the regulatory regions of many genes, including developmental regulators, suggesting a broad role for GAF in gene regulation (Steensel et al., 2003). GAF contains a zinc-finger DNA-binding domain, which mediates binding to GAGA motifs, and a BTB/POZ domain that mediates protein-protein interactions, allowing it to form homomeric and heteromeric complexes (Chetverina et al., 2021). The ability of GAF to bind DNA in a context-dependent manner and to recruit other regulatory proteins underlies its diverse functions. For instance, GAF interacts with ATP-dependent chromatin remodeling complexes of the SWI/SNF and ISWI families, facilitating nucleosome rearrangement and the creation of nucleosome-free regions that make chromatin accessible to other regulatory factors; this activity defines GAF as a “pioneer factor” (Rozovskaia et al., 1999; Shimojima et al., 2003; Xiao et al., 2001). This pioneer activity facilitates assembly of the pre-initiation complex, including RNA polymerase II, thereby priming genes for transcription (Tsai et al., 2016). Such pioneer activity is crucial during early embryonic development, when widespread changes in gene expression are needed to establish the body plan. Although GAF was first identified as an activator of *Ubx*, it can also act as a repressor in some contexts and has been implicated in Polycomb group (PcG)-mediated silencing (Horard et al., 2000; Mahmoudi et al., 2003). Thus, GAF is a context-dependent, multifunctional protein whose activity is shaped by the genomic landscape around its binding sites and by its protein partners with which it interacts.

In early *Drosophila* embryos, GAF binds thousands of genomic loci, including the promoters and enhancers of developmental genes. Together with Zelda, GAF is required during the maternal-to-zygotic transition (MZT), when it increases chromatin accessibility and drives widespread transcription during zygotic genome activation (ZGA) (Gaskill et al., 2021). GAF depletion also causes aberrant transcription of AAGAG satellite repeats and a reduction in H3K9me3, indicating GAF’s role in heterochromatin maintenance (Gaskill et al., 2023). Through this dual binding to euchromatin (activation) and heterochromatin (silencing), GAF helps establish differentiated chromatin states post MZT. Moreover, GAF remains associated with mitotic chromosomes at a large fraction of its interphase binding sites, and these bookmarked genes are reactivated more rapidly after mitosis, thereby establishing a role for GAF in transcriptional memory (Bellec et al., 2022). Maternally deposited GAF is essential for early *Drosophila* development; its depletion causes defects including asynchronous mitosis, chromosome fragmentation, and disrupted nuclear distribution during the early cleavage divisions (Bhat et al., 1996; Gaskill et al., 2021).

ThPOK (also known as Zbtb7b or c-Krox) was identified as the vertebrate homolog of GAF (vGAF) (Matharu et al., 2010). ThPOK is required for the differentiation of T-helper cells: it promotes the differentiation of CD4^+^ T cells in the thymus and maintains their function throughout life (He et al., 2005; Luckey et al., 2014; Rui et al., 2012). As in *Drosophila*, studies in vertebrates have identified vGAF binding sites in the intergenic regions of *Hox* complexes and these regions are depleted of histones and have insulator function (Srivastava et al., 2013). GAF is required for the activity of a boundary element located between *Hoxd13* and *Evx2* (Vasanthi et al., 2010; Yamagishi et al., 2007). We subsequently showed that vGAF is required for proper body axis development and for *hoxd4* regulation in zebrafish (Matharu et al., 2021).

GAF’s ability to act as both an activator and a repressor, coupled with its involvement in a wide range of developmental pathways from body plan formation to ZGA, solidifies its position as an important player in the proper development of the organism. Although the role of GAF in early embryonic development has been studied extensively in *Drosophila*, it remains unexplored in vertebrates. In this study, we investigated the role of vGAF in zebrafish development and gene regulation using a stable vGAF knockout (vGAF-/-) line. Because our previous analysis of *hox* gene expression was performed in vGAF morphants and F0 CRISPants, we also re-examined *hox* gene expression in vGAF-/- embryos.

## Results

### Phenotypic defects in vGAF-/- embryos

We previously showed that vGAF depletion in morphants and F0 CRISPants causes body axis deformities in zebrafish embryos (Matharu et al., 2021). Our spatiotemporal expression analysis showed that vGAF is expressed as early as the 16-cell stage, indicating maternal deposition (Supplementary Figure 1). To study vGAF function further in null embryos, we established a homozygous vGAF knockout line, identified by PCR-based genotyping (Supplementary Figure 2). The first generation of vGAF-/- adults (F2) did not produce any embryos; we therefore continued breeding vGAF+/- carriers to obtain F3 vGAF-/- adults. Approximately 90% of embryos from these F3 vGAF-/- parents ceased dividing at around 1-2 hpf, exhibited severe developmental defects, and did not survive beyond 3 hpf. The defective embryos exhibited cellular blebs, unequal cell divisions, and incorrect cleavage planes (Figure 1A). To examine cellular and nuclear morphology, we stained defective embryos with phalloidin, anti-β-tubulin, anti-lamin B1, and DAPI. Cleavage planes were misaligned, resulting in unequal cell division and blebs of variable size. In addition, lamin B1 and DAPI staining was abnormal, suggesting nuclear defects (Figure 1B). In a few embryos, the DAPI signal was dispersed throughout the cells; in others, it was brighter and punctate, with no clear lamin B1 signal, suggesting compromised nuclear integrity. Defective vGAF-/- embryos consisted of unequal cells, with blebs attached by very narrow junctions. Because of their fragility, most blebs and embryonic cells were lost during the immunostaining washes, leaving mainly yolk and very few intact embryos for imaging. This fragility suggests weak cell-cell junctions or other structural defects between cells, and it precluded further immunostaining experiments. The remaining vGAF-/- embryos, which continued to divide and survived beyond 2-3 hpf, were all phenotypically normal; we hereafter refer to them as “vGAF-/- escapees”. These escapees grew into morphologically normal adults. These findings suggest that vGAF is crucial for early embryonic cleavage, nuclear integrity, and overall embryo development.

**Figure 1:**
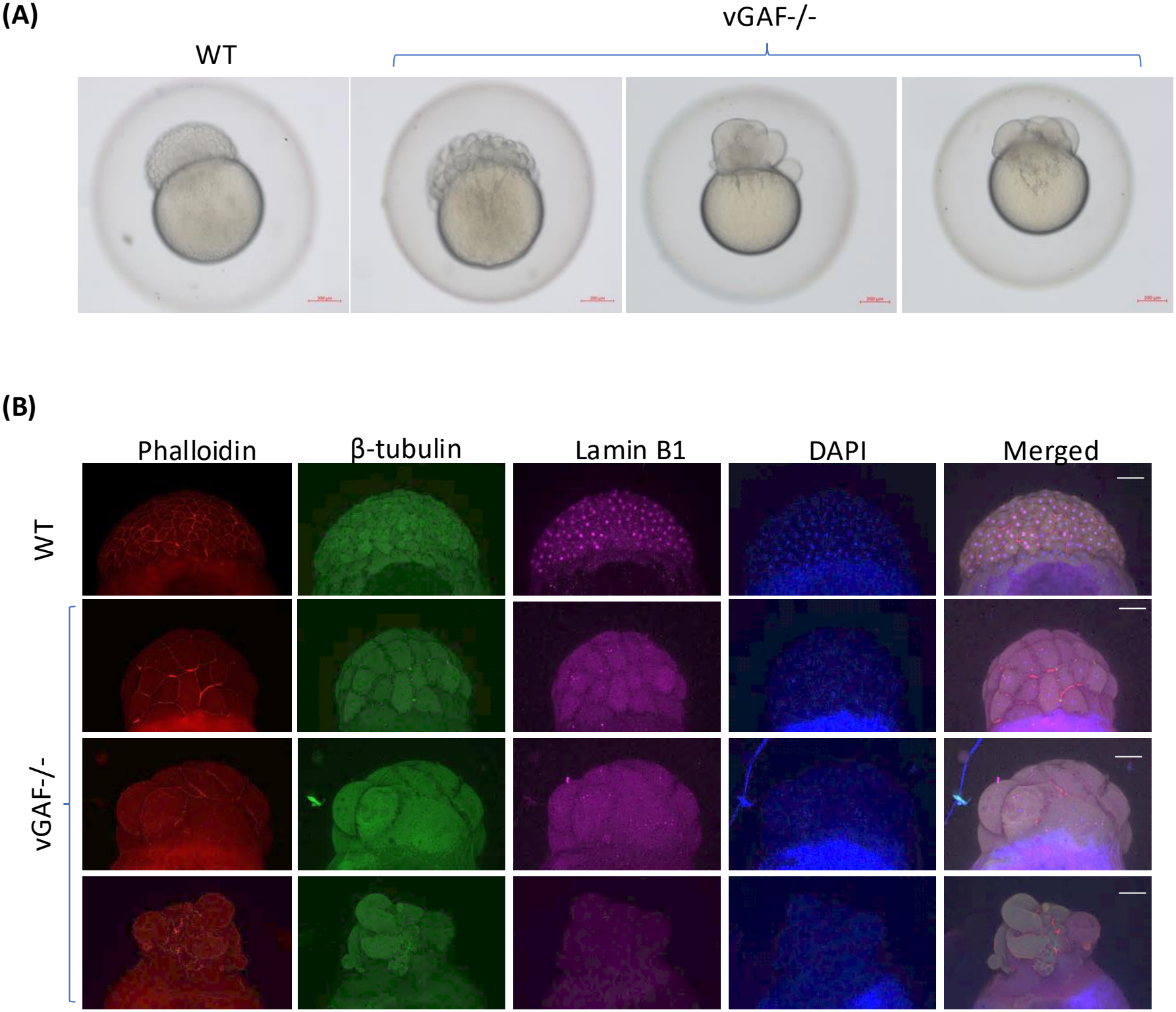
Developmental defects in vGAF-/- embryos. (A) Morphology of WT and vGAF-/- embryos at 2 hpf. (B) WT and vGAF-/- embryos stained with phalloidin, anti-β-tubulin, anti-lamin B1, and DAPI. Scale bars in (B), 100 μm.

### Transcriptomic landscape of vGAF-/- defective embryos

Because most vGAF-/- embryos were severely defective, we suspected large-scale deregulation of gene expression. To assess the effect of vGAF loss on the early embryonic transcriptome, we performed RNA sequencing (RNA-seq) of defective vGAF-/- embryos collected at ∼1.5 hpf and of stage-matched wild-type (WT) controls (16-cell stage). Principal component analysis (PCA) clearly separated vGAF-/- and WT samples (Supplementary Figure 3). Using thresholds of |log_2_ fold change| > 2 and adjusted P < 0.05, we identified 1372 differentially expressed genes (DEGs) in vGAF-/- embryos relative to WT controls, of which 519 were upregulated and 853 downregulated (Figure 2A). Significantly downregulated genes included regulatory factors, cell-signaling components, cell-cycle regulators, and structural genes, such as *etv5a*, *flot1a*, *syne2b*, *fgf12b*, *ncapg*, *btr16*, *gpr156*, and *cd109*. Highly upregulated genes included regulatory factors, amino acid transporters, signal transduction components, and metabolic enzymes, such as *prox1b*, *slc38a5b*, *slc38a4*, *sik2b*, *trim35-34*, *tfap2e*, *alpl*, and *prmt7*. We also observed dysregulation of several collagen genes: col4a5 and col11a2 were upregulated, while col8a1b, col28a1a, and col9a3 were downregulated.

**Figure 2:**
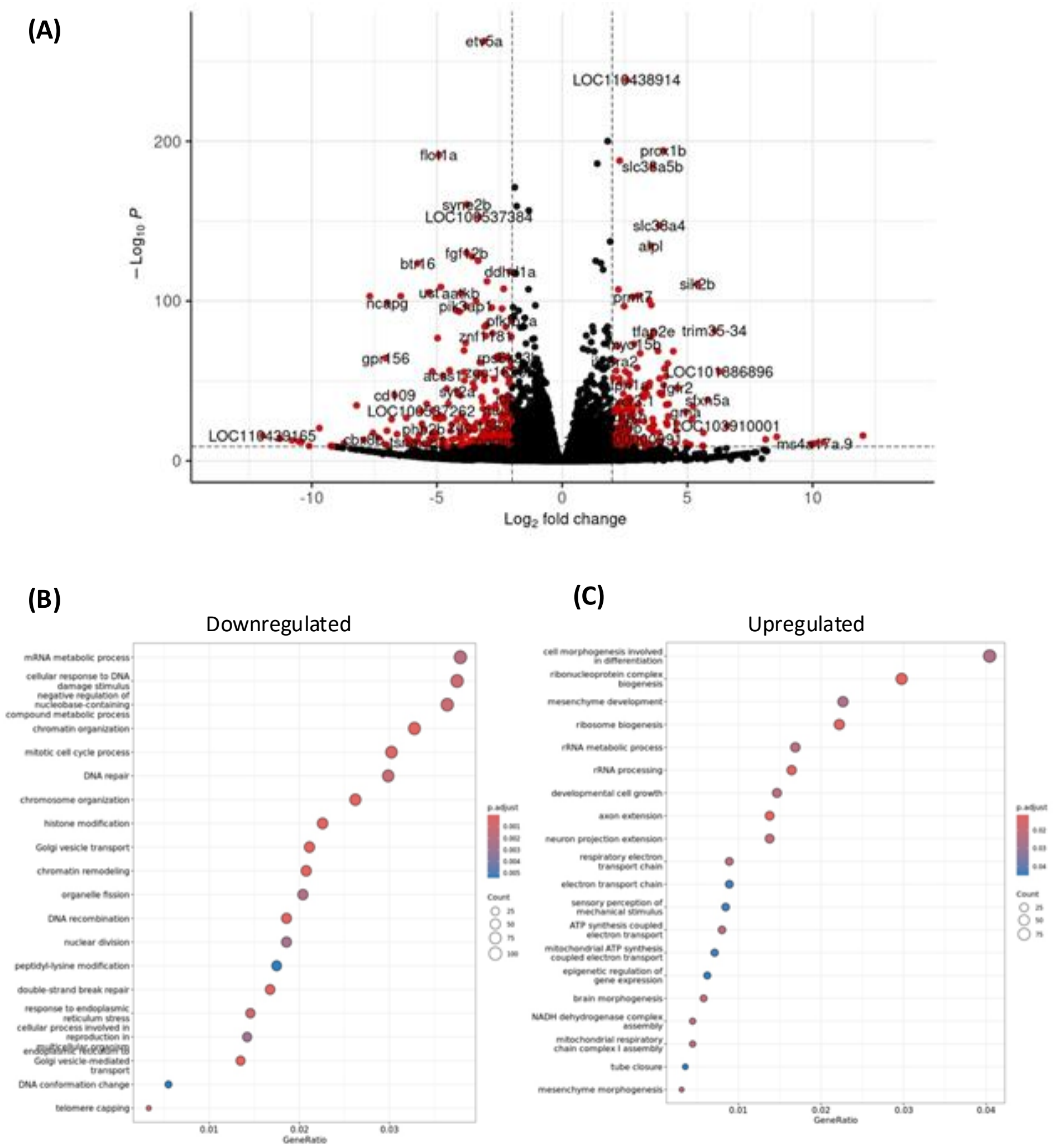
Role of vGAF in gene regulation. (A) Volcano plot of differential gene expression in vGAF-/- versus WT embryos. The x-axis shows log_2_ fold change (vGAF-/- vs WT), and the y-axis shows -log_10_ adjusted P value. Vertical dashed lines mark log_2_ fold change = ±2, and the horizontal dashed line marks -log_10_ adjusted P = 10. Each dot represents one gene; red dots indicate genes with |log_2_ fold change| > 2 and -log_10_ adjusted P > 10. (B, C) GO biological process terms enriched among genes downregulated (B) or upregulated (C) in vGAF-/- embryos relative to WT. Dot size indicates gene count, and color indicates adjusted P value.

Gene Ontology (GO) enrichment analysis of downregulated genes revealed significant overrepresentation of essential regulatory processes, including chromatin and chromosome organization, chromatin remodeling, histone modification, DNA repair, RNA metabolism, and nucleobase-containing compound metabolic process (Figure 2B). Consistent with the observed division defects, processes required for cellular and nuclear division, including the mitotic cell cycle, organelle fission, and nuclear division, were also enriched among the downregulated genes. Additional enriched processes related to trafficking included Golgi vesicle transport, endoplasmic reticulum-to-Golgi vesicle-mediated transport, and response to endoplasmic reticulum stress. Some of the genes of interest from the downregulated biological processes mentioned above are listed in Supplementary Table 1.

GO biological process enrichment analysis of upregulated genes identified overrepresentation across distinct developmental, metabolic and translational pathways. Among the most enriched categories were morphogenesis and neural differentiation, including cell morphogenesis involved in differentiation, mesenchyme development and morphogenesis, axon extension, neuron projection extension, brain morphogenesis, and tube closure (Figure 2C). Terms related to the translational machinery, such as ribonucleoprotein complex biogenesis, ribosome biogenesis, rRNA metabolic process, and rRNA processing, were also enriched. Multiple terms linked to mitochondrial respiratory chain assembly and electron transport were also enriched, including respiratory electron transport chain, ATP synthesis coupled to electron transport, mitochondrial ATP synthesis coupled to electron transport, NADH dehydrogenase complex assembly, and mitochondrial respiratory chain complex I assembly. Other enriched terms included epigenetic regulation of gene expression and sensory perception of mechanical stimulus. Some of the genes of interest from the upregulated biological processes mentioned above are listed in Supplementary Table 2.

### Expression of *hoxd* complex genes in vGAF-/- embryos

Earlier studies have identified vGAF binding sites in the intergenic regions of the *hoxd* complex of zebrafish. In vGAF CRISPants, *hoxd4* was misexpressed, whereas expression of the other *hoxd* genes tested was unaltered (Matharu et al., 2021). Because CRISPants are mosaic, not all cells lack vGAF, and effects on other *hoxd* genes may therefore have been masked. We therefore analyzed the expression of all *hoxd* complex genes in vGAF-/- escapees at 24 hpf by RNA *in situ* hybridization (RNA-ISH; Figure 3). Although *hoxd3* and *hoxd10* are not flanked by vGAF binding sites, they could still be affected by vGAF loss through distal effects. However, we did not observe any change in the expression domains of the *hoxd* genes or *evx2* in vGAF-/- escapees compared with WT embryos. In both WT and vGAF-/- escapees, *hoxd3a* was expressed in the hindbrain, more weakly along the spinal cord, and in a ventral domain adjacent to the anterior yolk, whereas *hoxd4a* was confined to the posterior hindbrain with a sharp anterior border lying caudal to the *hoxd3a* domain. Expression of *hoxd9* and *hoxd10* begins at the middle of the body axis and extends posteriorly (Trainor & Krumlauf, 2001). We further analyzed the expression levels of hox genes in RNA-seq data from vGAF-/- defective embryos versus WT control embryos and found significant downregulation of hoxd2a and upregulation of *hoxd4a* (Supplementary Figure 4), suggesting that vGAF is required for the regulation of certain hox genes.

**Figure 3:**
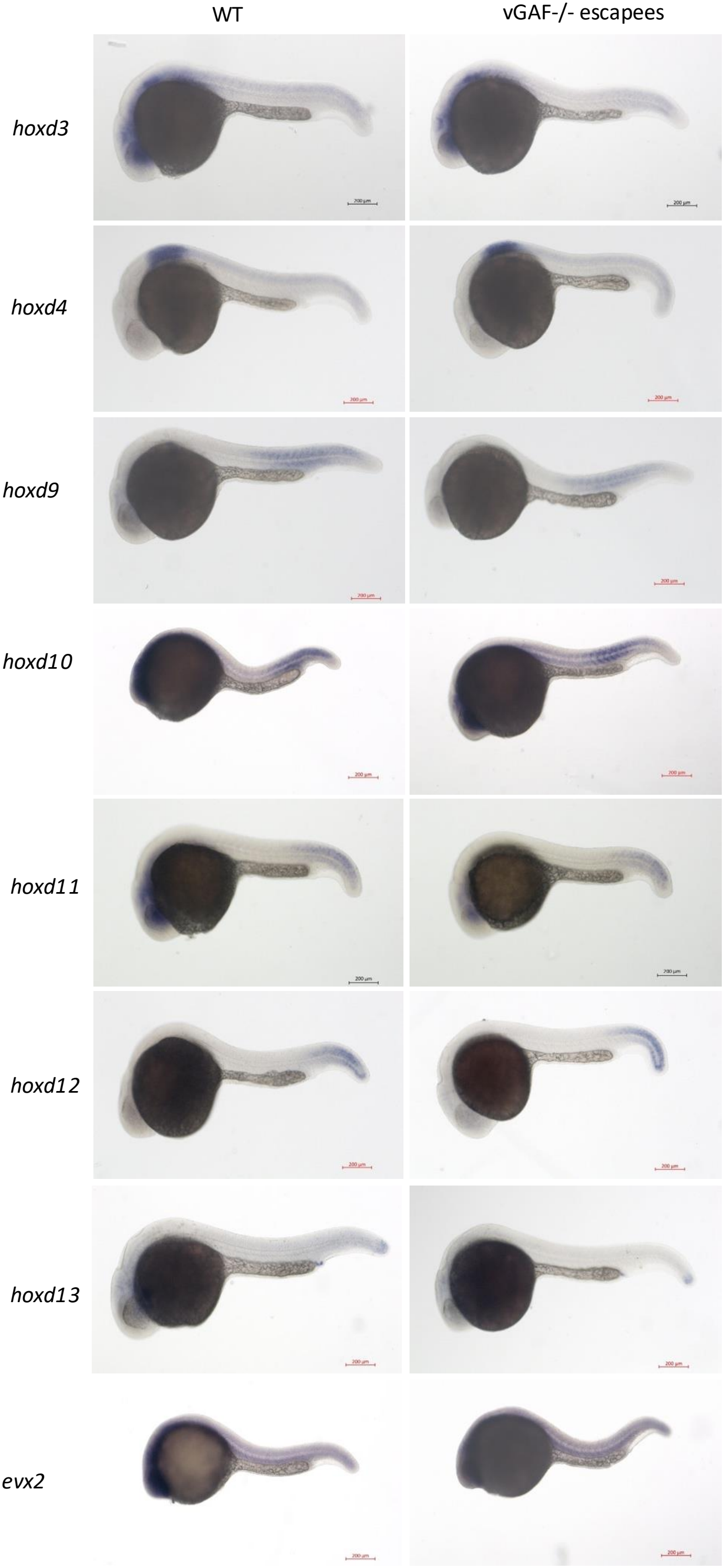
Expression profile of *hoxd* complex genes in vGAF-/- escapees. RNA-ISH for *hoxd* complex genes and *evx2* in 1 dpf WT and vGAF-/- escapee embryos.

*Hox* genes also regulate body segmentation and body axis formation. Although vGAF-/- escapees showed no external phenotypic defects, we examined somite number and morphology, which define the body segments, by RNA-ISH for *xirp2a*, a marker of somite boundaries, at 2 dpf, when somitogenesis is complete (Figure 4A and 4B). Somite morphology was comparable between genotypes, and somite number did not differ significantly between WT and vGAF-/- escapee embryos. Thus, body segmentation is unaltered in vGAF-/- escapees. We further examined whether vGAF-/- escapees had larval defects that are not externally visible, such as in the pharyngeal arches and craniofacial structures. By the larval stage, craniofacial structures are well defined and can be visualized by staining bone with alizarin red and cartilage with alcian blue. We used 10 dpf WT and vGAF-/- escapee larvae raised at the same density to avoid size differences caused by crowding. The larval pharyngeal skeleton consists of the mandibular arch, the hyoid arch, and five pairs of ceratobranchials. All bone and cartilage elements were comparable between WT and vGAF-/- escapee larvae (Figure 5A), indicating that craniofacial skeletal development is unaffected in vGAF-/- escapees. Hox genes also play a crucial role in the development of the secondary body axis. In mice, *Hoxa* and *Hoxd* genes regulate the proximal-distal patterning of the developing limbs (Kmita et al., 2005; Zakany & Duboule, 2007). Misregulation of Hox genes is linked to limb defects. In zebrafish, the secondary body axis gives rise to the pectoral fins. To investigate the role of vGAF in *hoxd* gene regulation during secondary axis development, we examined pectoral fin development by staining 10 dpf WT and vGAF-/- escapee larvae with alcian blue. We did not observe any developmental defects in the pectoral fins (Figure 5B). We also measured the proximal-distal length of the cartilaginous endoskeletal disc and the fin fold and found no significant differences between WT and vGAF-/- escapees (Figure 5C). Thus, craniofacial and pectoral fin development appear normal in vGAF-/- escapee larvae.

**Figure 4:**
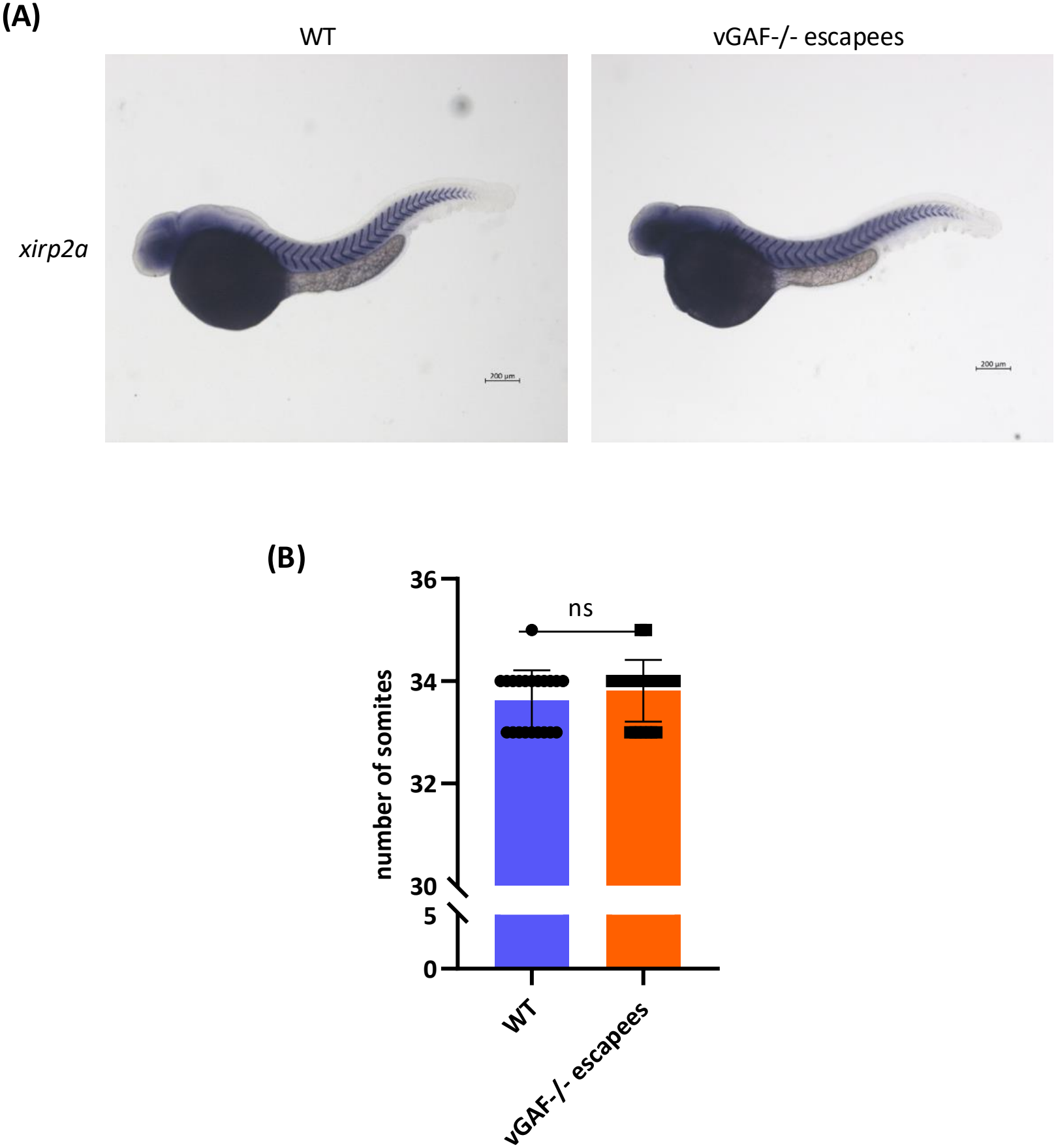
Body segmentation in 2 dpf vGAF-/- escapees. (A) Somite boundaries marked by *xirp2a* RNA-ISH in 2 dpf embryos. (B) Number of somites in 2 dpf WT and vGAF-/- escapee (n= 21 embryos each). An unpaired t-test was used to calculate statistical significance in (B), P value= 0.9291

**Figure 5:**
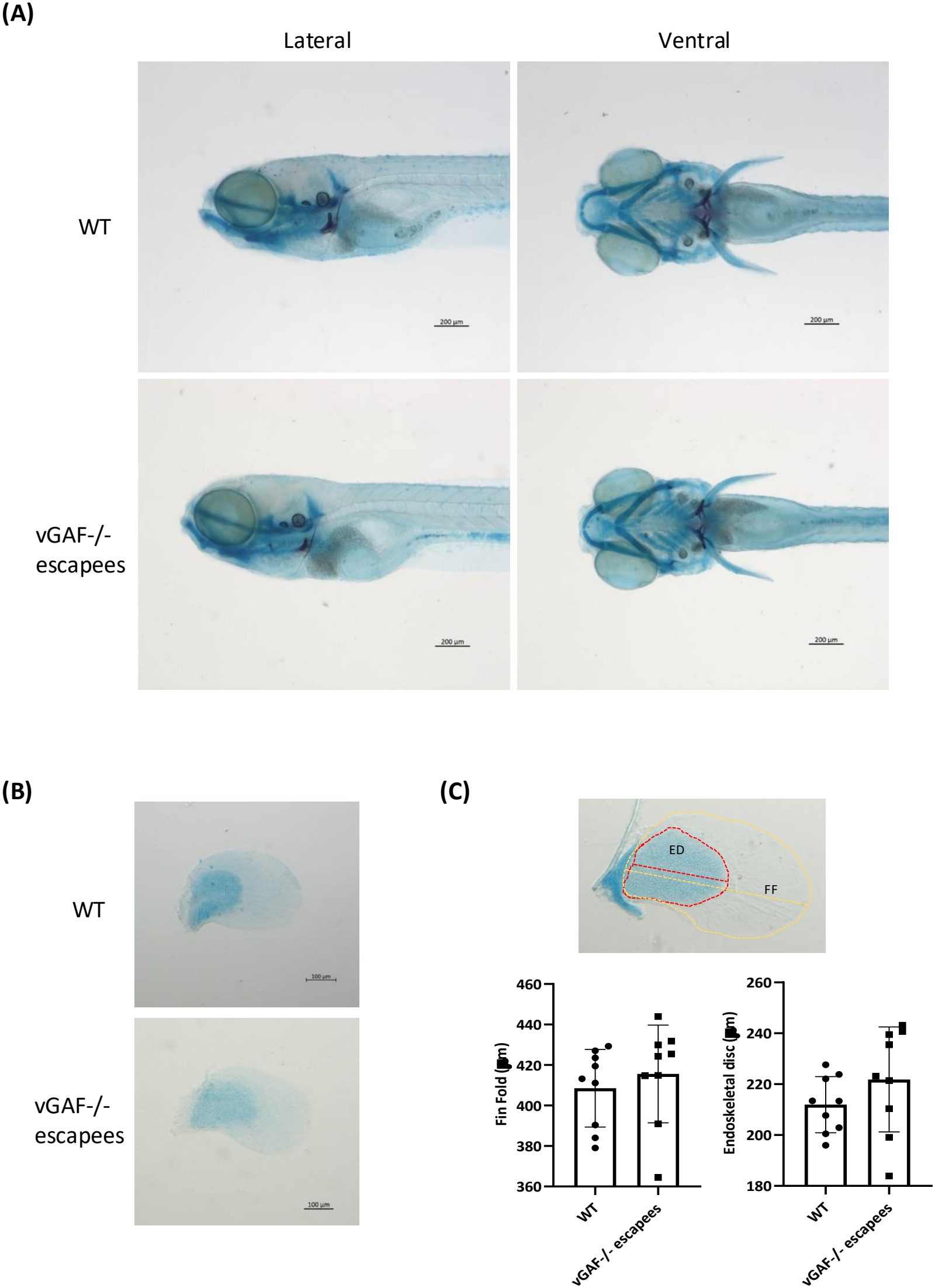
Craniofacial features and pectoral fin development in vGAF-/- escapees. (A) Craniofacial bone and cartilage in 10 dpf WT and vGAF-/- escapee larvae stained with alizarin red and alcian blue, respectively (lateral and ventral views). (B) Pectoral fins dissected from 10 dpf WT and vGAF-/- escapee larvae and stained with alcian blue. The dark blue region is the endoskeletal disc, and the surrounding transparent tissue is the fin fold. (C) Proximal-distal length of the fin fold (FF) and endoskeletal disc (ED) in WT and vGAF-/- escapees; the image at the top shows how FF and ED lengths were measured. (n=9 each WT and vGAF-/-). Unpaired t-test was used to calculate statistical significance in (C), P-value for FF=0.5041, P-value for ED= 0.2215

### Fertility rate and embryonic viability in vGAF-/- escapee fish across generations

While maintaining the vGAF-/- line, we observed that adult mutants were more susceptible to localized infections (visible as red/brown spots) and had higher mortality than WT controls. This observation is consistent with the known role of vGAF/ThPOK in immunity (T-cell differentiation). In addition, early generations of vGAF-/- adults had compromised fertility, and most of their embryos were severely defective and did not survive beyond 2-3 hpf. To determine whether reproductive capacity and embryo survival changed over time, we monitored breeding success and embryo quality across successive generations. Breeding success of vGAF-/- incrosses increased progressively up to F6 (Figure 6A), and the proportion of defective embryos declined steadily, from ∼90% in F3 to ∼19% in F8 (Figure 6B). Although overall survival increased, the morphology and severity of defects in non-surviving embryos remained unchanged compared with earlier generations. Interestingly, breeding success declined again after F6 (Figure 6A).

**Figure 6:**
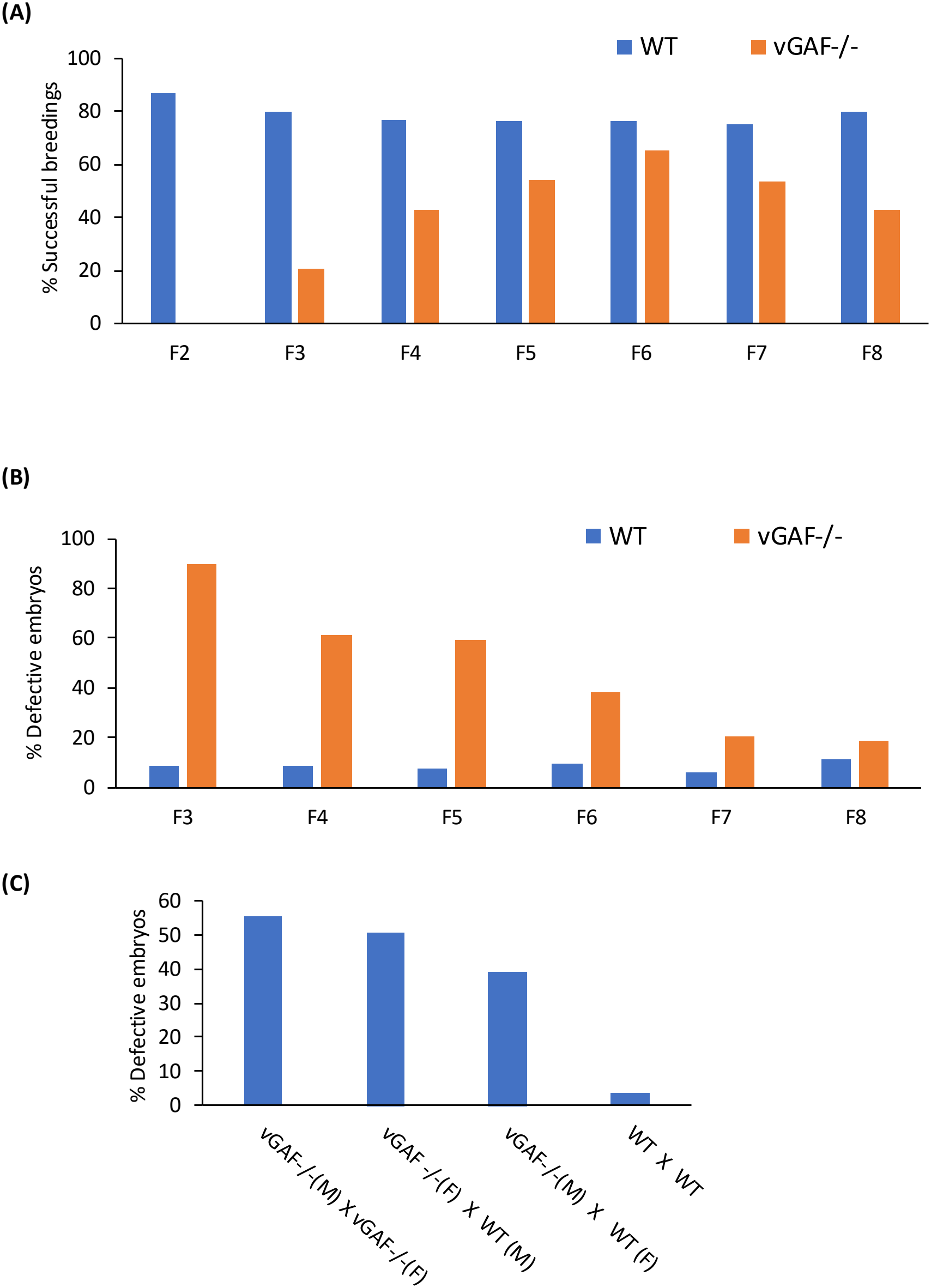
Fertility rate and embryonic viability in vGAF-/- escapee fish across generations. (A) Percentage of successful breedings in vGAF-/- escapee and WT incrosses across generations. (B) Percentage of defective embryos from vGAF-/- escapee and WT incrosses across generations. (C) Percentage of defective embryos from vGAF-/- incrosses, reciprocal outcrosses of F4 vGAF-/- females (F) or males (M) with WT, and WT incrosses. Graphs show percentages obtained from multiple breedings for each generation and genotype.

To evaluate the relative maternal versus paternal contributions of vGAF to early embryonic integrity, we performed reciprocal outcrosses between F4 vGAF-/- adults and WT controls. Crosses between vGAF-/- females and WT males, as well as between vGAF-/- males and WT females, produced defective embryos from both parental contributions (Figure 6C). However, maternal loss of vGAF resulted in a higher percentage of defective embryos (∼50%) than paternal loss (∼39%), indicating a predominantly maternal contribution to early embryonic viability.

## Discussion

GAF is a master transcription factor that regulates several key developmental processes. In *Drosophila*, GAF is required for proper nuclear division and nuclear integrity in early embryos, as well as for mitotic memory transfer, germ cell development, and the MZT, and it can both activate and repress genes. The identification of vGAF raised two questions: does it retain the functions of *Drosophila* GAF, and has it acquired new ones? Our spatial and temporal expression analysis showed that vGAF is expressed as early as the 16-cell stage, indicating maternal deposition. vGAF-/- embryos derived from vGAF-/- parents exhibited severe phenotypes: in the F3 generation, approximately 90% of embryos arrested at around 1-2 hpf, with unequal cleavage planes, cellular blebbing, fragile cell-cell junctions, and compromised nuclear integrity, as evidenced by fragmented DAPI signals and a lack of lamin B1 organization. These phenotypes closely mirror the classic early developmental defects observed upon GAF depletion in *Drosophila,* where maternal loss of GAF leads to asynchronous nuclear division, anaphase bridges, chromosome fragmentation, and severe cleavage disruptions (Bhat et al., 1996; Farkas et al., 1994). These similarities suggest that vGAF has retained an essential role in maintaining chromatin structure and nuclear integrity during rapid early embryonic mitoses in vertebrates.

RNA-seq of defective vGAF-/- embryos at 1.5 hpf provides insight into the basis of their developmental arrest. Downregulated genes were strongly enriched for chromatin and chromosome organization, histone modification, DNA repair, and mitotic division. In *Drosophila*, GAF functions as a pioneer factor that opens chromatin to allow recruitment of transcriptional machinery and chromatin remodelers (Bellec et al., 2022; Gaskill et al., 2021). The significant downregulation of chromatin remodeling and DNA repair machinery in vGAF-/- embryos suggests that vGAF may be similarly required to establish an accessible chromatin architecture that is essential for genome stability during the early rounds of replication. Furthermore, we observed widespread disruption of RNA metabolism. Early embryos depend entirely on maternally deposited transcripts until zygotic genome activation during the MZT. The downregulation of RNA metabolic pathways suggests that vGAF may be required for the proper processing and turnover of maternal mRNAs. Conversely, pathways related to ribosome biogenesis, rRNA synthesis, and mitochondrial function were significantly upregulated. Although direct regulation of ribosome biogenesis by GAF is not well documented, this increase may reflect a stress response that preserves protein-synthesis capacity during transcriptional stress. In Drosophila, GAF depletion alters mitochondrial morphology, size, and number during spermatogenesis (Dorogova et al., 2014). However, its role in regulating mitochondrial gene expression has not yet been elucidated. In vGAF-/- embryos, transcripts encoding respiratory-chain components increased, including both mtDNA-encoded and nuclear-encoded subunits (Figure 2C). Two explanations, which are not mutually exclusive, could account for this. Eggs from vGAF-/- females may contain more mitochondria or more mitochondrial DNA, which would raise mitochondrial transcript levels. Alternatively, vGAF may regulate genes required for mitochondrial function, directly or indirectly, during oogenesis. Because nuclear-encoded subunits were also increased, the change is unlikely to reflect mitochondrial DNA copy number alone and may instead involve a coordinated mitochondrial biogenesis program. In either case, it may represent a compensatory response to bioenergetic stress as early embryonic cells attempt to sustain rapid cleavage divisions despite metabolic and division defects. Measuring mitochondrial DNA copy number and mitochondrial mass in mutant eggs will help distinguish between these possibilities.

Our findings suggest that vGAF may have a conserved role in regulating mitochondrial integrity and biogenesis and in maintaining the bioenergetic capacity required to sustain rapid early cell divisions, and that its absence induces bioenergetic stress as early embryonic cells attempt to compensate for metabolic and division defects. We also observed both up- and downregulation of collagen genes. vGAF/ThPOK (c-Krox) activates type I collagen expression by binding to its promoter in fibroblasts (Galéra et al., 1994; Kypriotou et al., 2007). However, vGAF can also mediate repression of the *COL1A1* gene by recruiting the NF-kB subunit p65 to its promoter (Beauchef et al., 2012). vGAF may therefore fine-tune collagen expression through context-dependent interactions.

In *Drosophila*, GAF acts in concert with Polycomb and Trithorax group complexes to regulate homeotic gene clusters. In our study, early defective vGAF-/- embryos exhibited significant misregulation of specific *Hox* cluster genes, including the upregulation of *hoxd4a* and downregulation of *hoxb2a*. This observation is consistent with our earlier finding that *hoxd4* expression is deregulated in vGAF CRISPants. However, vGAF-/- escapees that survived beyond 2-3 hpf showed no defects in *hoxd* gene expression, segmentation, pectoral fin development, or craniofacial cartilage and bone patterning. These observations suggest either that vGAF is required for the fine-tuning of Hox gene expression during the earliest stages of transcriptional activation or that escapee embryos rely on redundant regulatory mechanisms or secondary transcription factors that suffice to establish normal body axis patterning once the critical early cleavage window is bypassed.

Another notable finding is the marked improvement in breeding success and embryo survival across successive generations of vGAF-/- fish. The gradual attenuation of the mutant phenotype over generations suggests the activation of adaptive mechanisms. In genetic knockouts, degradation of mutant transcripts (e.g., by nonsense-mediated decay) can trigger transcriptional adaptation through upregulation of paralogs or redundant pathways (Buglo et al., 2020; El-Brolosy et al., 2019). It has been reported in zebrafish, but it is not a universal response across all mutants. The effect depends on the gene and mutation, and can differ between stable mutants and acute gene knockdown. The zebrafish genome encodes more than 50 *zbtb* genes, some of which could compensate for the loss of vGAF. Alternatively, transgenerational epigenetic modifications inherited through the germline may progressively alter chromatin accessibility, allowing the embryo to bypass the requirement for vGAF pioneer activity during early cleavage.

In summary, our study establishes vGAF as a crucial, predominantly maternal factor required for nuclear integrity, early mitotic cleavage and transcriptomic balance in zebrafish. While its core roles in chromatin architecture and early cell division are conserved from *Drosophila* to zebrafish, its involvement in vertebrate-specific processes, including CD4+ T-helper cell differentiation as ThPOK, collagen regulation and mitochondrial homeostasis, may reflect functional expansion. Furthermore, the transgenerational rescue observed in vGAF-/- lineages highlights the plasticity of embryonic regulatory networks in adapting to the loss of a key pioneer factor.

## Acknowledgements

We thank all present and former members of the RKM laboratory for helpful discussions and critical input. We also thank Dr. Megha Kumar for her suggestions and technical inputs throughout the study. We thank the CSIR-CCMB fish facility and the central instrumentation facility for their support.

## Data availability

The RNA sequencing data generated in this study have been deposited in the NCBI Gene expression Omnibus (GEO) under accession GSE351845. All other data supporting the findings of this study are available within the article and its supplementary materials.

## Author contributions

SY developed the concepts, designed and performed experiments, analyzed data, and wrote the manuscript. AK performed genotyping and embryo collections. MN performed transcriptomic analysis and prepared figures. DTS supervised the transcriptomic analysis. RKM conceived the project, developed the concepts, analyzed data, and supervised the manuscript writing.

## Materials and methods

### Zebrafish husbandry and ethics statement

Zebrafish (*Danio rerio*) of the Tübingen background were maintained at 28.5 °C on a 14 h light / 10 h dark cycle under standard conditions. Embryos were obtained by natural spawning and staged according to Kimmel et al. (1995). All animal procedures were approved by the Institutional Animal Ethics Committee of CSIR-CCMB and were performed in accordance with the guidelines.

### vGAF CRISPR-Cas9 knockout line

We used the vGAF-knockout founder fish (F0) generated in our previous study (Matharu et al., 2021) to establish the homozygous knockout line used in this study. WT, heterozygous, and homozygous fish were identified by PCR-based genotyping (Supplementary Figure 2).

### Immunostaining

Embryos at the desired stage were collected and fixed in 4% paraformaldehyde at 4 °C overnight. Next, the embryos were washed with PBST, dechorionated, and permeabilized by incubating in PBS + 1% Triton X-100 for 30 min at room temperature on a shaker. Embryos were then stained with phalloidin (1:500) overnight at 4 °C. The next day, phalloidin was removed, and embryos were washed three times with PBST at room temperature. Embryos were then transferred to a blocking buffer (PBST + 1% BSA) and incubated for 1 hour at room temperature. Embryos were incubated with primary antibodies (1:1000) overnight at 4 °C. The next day, the primary antibodies (Anti-Lamin B1, ab16048, Abcam and Anti-tubulin, ab6160, Abcam) were removed, and embryos were washed three times with PBST at room temperature. Embryos were then incubated with secondary antibodies (Alexa Fluor 488, 106-545-003, JIR; Alexa Fluor 594, 106-585-003, JIR), diluted 500-fold, for 1 hour at room temperature in the dark. Embryos were washed three times with PBST and then stained with DAPI for 20 minutes at room temperature. After three washes with PBST, embryos were imaged using a Leica SP8 confocal microscope.

### Probe synthesis and RNA *in situ* hybridization

For each gene, a unique 300-800 bp region was PCR-amplified using primers carrying T7 and SP6 promoter sequences as overhangs. Digoxigenin (DIG)-labeled sense and antisense RNA probes were transcribed *in vitro* using the DIG RNA Labeling Kit (SP6/T7; Roche, cat. no. 11175025910). After DNase treatment, the labeled RNA probes were purified using mini-Quick Spin Columns (Roche, cat. no. 11814427001). Probe integrity and DNA template removal were assessed on a 2% agarose gel.

For each experiment, at least 25 embryos were collected per sample, and the experiment was repeated at least 3 times. Stage-matched WT and vGAF knockout embryos were fixed in 4% paraformaldehyde (PFA) overnight at 4 °C. The next day, the embryos were sequentially dehydrated in methanol (25%, 50%, 75%, and 100%) and stored at -30 °C until further use. Samples were then rehydrated using a graded PBST series (25%, 50%, 75%, and 100%). Embryos were washed twice with PBST for 10 min at room temperature (RT). Embryos were washed with hybridization wash buffer (HW) pre-warmed to 65 °C and then incubated in hybridization mix (HM) at 65 °C for 4 h. HM was then replaced with pre-warmed DIG-labeled probe diluted in HM (0.5 ng/μl), and embryos were incubated at 65 °C overnight. The next day, the probes were recovered for reuse. Embryos were washed at 65 °C for 10 min each in HM, 75% HW/25% 2× SSC, 50% HW/50% 2× SSC, 25% HW/75% 2× SSC, and 2× SSC, followed by two 20-min washes in 0.2× SSC at 65 °C. Samples were then brought to RT and gradually transferred to 1× TBST. Samples were blocked in blocking buffer (10% heat-inactivated fetal bovine serum in 1× TBST) for 2 h at RT. Samples were incubated overnight at 4 °C on a shaker with alkaline phosphatase-conjugated anti-DIG antibody (1:5000 in blocking buffer). After removal of the antibody solution, samples were washed four times with 1× TBST (10 min each, RT) and then four times with alkaline buffer (NTMT; 10 min each, RT). Equal volumes of NTMT and 1-Step NBT/BCIP substrate solution (Thermo Scientific, cat. no. 34042) were mixed and added to the samples. Signal development was monitored continuously, and once sufficient signal had developed, the reaction was stopped by replacing the substrate-containing solution with 4% PFA and incubating at RT for 20 min. Samples were then washed three times with 1× PBST at RT and stored in PBS until imaging. In experiments comparing target gene expression between WT and mutant embryos, ISH reactions were stopped simultaneously.

### RNA sequencing and data analysis

RNA was isolated from defective vGAF-/- embryos and stage-matched WT embryos using the MN-RNA isolation kit according to the manufacturer’s protocol. RNA quality was assessed on an Agilent TapeStation, and samples with an RNA integrity number (RIN) > 8 were used for library preparation with the TruSeq RNA Library Prep Kit. The resulting libraries were sequenced on the Illumina NovaSeq 6000 platform to obtain at least 40 million 150 bp paired-end reads per sample. Raw paired-end FASTQ files were quality-checked with FastQC and MultiQC. Residual adapter sequences at the 5‘ and 3‘ ends were trimmed with Trimmomatic. Trimmed reads were aligned to the *Danio rerio* genome (GRCz11/danRer11) with STAR. Read counts per gene were obtained with featureCounts, and differential expression analysis was performed with DESeq2. GO enrichment analysis was performed with clusterProfiler, and volcano plots were generated with EnhancedVolcano.

### Skeletal and cartilage double-staining

For skeletal and cartilage double staining we used the acid free protocol (Walker & Kimmel, 2007). Larvae at the desired stage were fixed in 4% paraformaldehyde at 4 °C overnight. The next day, samples were washed twice with PBST. Samples were dehydrated in 50% ethanol for 10 min at RT. Samples were then stained overnight at RT with shaking in freshly prepared acid-free double-staining solution (10 μl of solution B per 1 ml of solution A; solution A: 0.03% alcian blue and 125 mM MgCl_2_ in 70% ethanol; solution B: 0.5% alizarin red). After removing the staining solution, the samples were washed with water for 5 minutes. Bleaching solution (1.5% H_2_O_2_, 1% KOH) was then added, and the samples were incubated in the dark with the lids open until the eye and body pigments were cleared (approximately 30 minutes). Tissues were then cleared in 20% glycerol/0.25% KOH at RT for 2 h to overnight, transferred to 50% glycerol/0.1% KOH, and imaged within a week.

---

**Supplementary Figure 1: Spatiotemporal expression of vGAF during early zebrafish development.**

RNA ISH for vGAF in WT embryos at the 16-cell stage, bud stage and 1 dpf, using an antisense probe (top row) or a sense control probe (bottom row).

**Supplementary Figure 2: PCR-based genotyping of vGAF knockout fish**

(A) Representative agarose gel showing PCR products from the wild-type (WT) and knockout (KO) vGAF alleles in progeny of vGAF+/- parents. (B) Schematic of the vGAF deletion aligned to the WT vGAF sequence. The red arrow represents the sequenced region; the blank region within the arrow is the deletion. (C) Chromatogram of the vGAF KO allele; the red dashed box marks the deleted region.

**Supplementary Figure 3: Principal component analysis of WT and vGAF-/- RNA-seq samples.** PCA of RNA-seq samples from wild-type (WT; n = 3) and vGAF knockout (vGAF_KO; n = 2) embryos. PC1 accounts for 92.3% of the total variance and separates the genotypes; PC2 accounts for 3.6%.

**Supplementary Figure 4: Expression of *hox* genes in vGAF-/- defective embryos.** Expression of *hox* genes in defective vGAF-/- embryos versus 16-cell-stage WT embryos, from RNA-seq data. The x-axis shows log_2_ fold change (vGAF-/- vs WT), and the y-axis shows -log_10_ P value. Vertical dashed lines mark log_2_ fold change = ±1, and the horizontal dashed line marks -log_10_ P = 5. Each dot represents one gene: red, genes passing both thresholds; green, genes passing only the fold-change threshold; gray, non-significant genes.

**Supplementary Table 1: List of a few downregulated genes from enriched biological processes**

**Supplementary Table 2: List of a few upregulated genes from enriched biological processes**

