## Supplementary Figure for "From *Drosophila* to Zebrafish: Conserved Maternal Requirements and Vertebrate Innovations of vGAF/ThPOK"

### Supplementary Table 1: List of a few downregulated genes from enriched biological processes

| S. No. | Gene | Function | log2FC | padj | Reference |
| --- | --- | --- | --- | --- | --- |
| **1.** | ***ncapg*** | Condensin I subunit G; compacts and resolves sister chromatids for mitotic segregation. | -6.81 | 7.8E-65 | (Seipold et al., 2009) |
| **2.** | ***mcm3*** | Subunit of the MCM2–7 replicative helicase; licenses replication origins. | -4.16 | 1.3E-17 | (Remus et al., 2009) |
| **3.** | ***nek10*** | NIMA-related kinase; G2/M checkpoint control after DNA damage. | -4.08 | 5.2E-10 | (Moniz & Stambolic, 2011) |
| **4.** | ***eya2*** | Tyrosine phosphatase/transcriptional co-activator; dephosphorylates H2AX-Y142 to promote DNA repair. | -3.32 | 1.6E-20 | (Cook et al., 2009; Krishnan et al., 2009) |
| **5.** | ***dclre1c*** | Artemis nuclease; processes DNA ends in non-homologous end joining. | -6.18 | 1.8E-05 | (Moshous et al., 2001) |
| **6.** | ***loxl2a*** | Lysyl oxidase-like 2; oxidizes H3K4me3 to promote chromatin compaction; also crosslinks ECM collagen. | -2.06 | 9.2E-18 | (Cebrià-Costa et al., 2020; Vallet & Ricard-Blum, 2019) |
| **7.** | ***ing5a*** | ING5; subunit of HBO1 and MOZ/MORF histone acetyltransferase complexes. | -1.56 | 9.0E-06 | (Doyon et al., 2006) |
| **8.** | ***hmgn7*** | HMGN nucleosome-binding protein; modulates chromatin compaction and accessibility. | -1.50 | 9.5E-49 | (Nanduri et al., 2020) |
| **9.** | ***kdm6bb*** | KDM6B/JMJD3; demethylates repressive H3K27me2/3. | -2.12 | 8.0E-33 | (Agger et al., 2007) |
| **10.** | ***sumo2a*** | SUMO2 paralog; SUMOylates chromatin and mitotic proteins. | -1.93 | 4.1E-45 | (X.-D. Zhang et al., 2008) |
| **11.** | ***samd4a*** | Smaug homolog; RNA-binding translational repressor that triggers mRNA decay. | -3.09 | 3.7E-41 | (Baez & Boccaccio, 2005; Tadros et al., 2007) |
| **12.** | ***esrp1*** | Epithelial splicing regulatory protein 1; controls epithelial splicing | -2.97 | 3.3E-20 | (Warzecha et al., 2009) |

| | | | | | |
|---|---|---|---|---|---|
| | | programs (e.g., Fgfr2 IIIb/IIIc). | | | |
| **13.** | ***rbm24b*** | RNA-binding protein regulating alternative splicing and mRNA stability. | -2.38 | 9.9E-14 | (Jiang et al., 2014; Yang et al., 2014) |
| **14.** | ***syne2b*** | Nesprin-2; LINC complex protein linking the nucleus to the actin cytoskeleton. | -3.69 | 1.7E-142 | (Crisp et al., 2006) |
| **15.** | ***amotl2b*** | Angiomotin-like 2; links junctions to actin and regulates Hippo/YAP signalling. | -2.44 | 7.6E-74 | (Hultin et al., 2014) (Wang et al., 2011) |
| **16.** | ***ero1a*** | ER oxidoreductin 1α; drives oxidative protein folding (disulfide-bond formation) in the endoplasmic reticulum. | -3.16 | 1.8E-49 | (Cabibbo et al., 2000) |
| **17.** | ***hhip*** | Hedgehog-interacting protein; binds Hedgehog ligands and attenuates signalling; itself a Hedgehog target. | -2.12 | 1.8E-21 | (Chuang & McMahon, 1999) |
| **18.** | ***etv5a*** | ETS-family transcription factor; FGF/MAPK-responsive target gene. | -3.10 | 0.0E+00 | (Roehl & Nüsslein-Volhard, 2001) |
| **19.** | ***elovl4b*** | ELOVL4 fatty-acid elongase; synthesizes very-long-chain (≥C24) fatty acids. | -3.08 | 1.8E-108 | (Monroig et al., 2010) |

**Supplementary Table 2: List of a few upregulated genes from enriched biological processes**

| S.No. | Gene | Function | log2FC | padj | references |
|---|---|---|---|---|---|
| **1.** | ***prmt7*** | Type III protein arginine methyltransferase; monomethylates Sm proteins (snRNP biogenesis) and histones. | 3.15 | 5.2E-08 | (Feng et al., 2013; Gonsalvez et al., 2007) |
| **2.** | ***polr1b*** | Second-largest subunit of RNA polymerase I, which transcribes ribosomal RNA. | 1.00 | 5.1E-10 | (Sanchez et al., 2020) |
| **3.** | ***pole3*** | POLE3/CHRAC17; histone-fold subunit of DNA polymerase ε and the CHRAC remodeling complex; H3–H4 chaperone. | 1.91 | 6.4E-55 | (Bellelli et al., 2018; Poot et al., 2000) |
| **4.** | ***bend3*** | BEN-domain repressor; heterochromatin and rDNA silencing; recruits PRC2 to bivalent promoters. | 1.55 | 7.5E-28 | (Khan et al., 2015; Sathyan et al., 2011; J. Zhang et al., 2022) |
| **5.** | ***scml2*** | Polycomb-group protein (SCM-like 2); RNA-guided chromatin binding and target-gene repression. | 2.51 | 1.7E-39 | (Bonasio et al., 2014) |
| **6.** | ***fgfr2*** | FGF receptor 2; receptor tyrosine kinase. | 4.44 | 3.5E-55 | (Ornitz & Itoh, 2015) |
| **7.** | ***prmt8b*** | PRMT8; membrane-associated, neural-enriched arginine methyltransferase. | 3.96 | 4.5E-69 | (Lee et al., 2005; Lin et al., 2013) |

| | | | | | |
|---|---|---|---|---|---|
| **8.** | ***zic2a*** | Zic2 zinc-finger transcription factor; neural plate and forebrain patterning. | 2.92 | 2.3E-31 | (Sanek & Grinblat, 2008) |
| **9.** | ***cxcr4a*** | Chemokine receptor CXCR4a; directs cell migration. | 2.73 | 4.5E-51 | (Nair & Schilling, 2008) |
| **10.** | ***plxnb1b*** | Plexin-B1; semaphorin receptor regulating RhoA and the actin cytoskeleton. | 2.72 | 7.4E-120 | (Swiercz et al., 2002; Tamagnone et al., 1999) |
| **11.** | ***robo3*** | Roundabout 3; axon guidance receptor. | 2.12 | 1.3E-20 | (Sabatier et al., 2004) |
| **12.** | ***her8a*** | Hes-related bHLH transcriptional repressor; Notch/Su(H) target that inhibits neurogenesis. | 3.93 | 5.8E-62 | (Chung et al., 2011) |
| **13.** | ***slc38a4*** | SNAT4; sodium-coupled neutral amino-acid transporter (system A). | 3.95 | 2.2E-184 | (Bröer, 2014) |
| **14.** | ***hsp70.1*** | Stress-inducible Hsp70 chaperone; refolds and protects proteins under stress. | 2.54 | 1.2E-33 | (Mayer & Bukau, 2005) |
| **15.** | ***marcksl1a*** | MARCKS-like 1; membrane-associated actin-binding protein that bundles actin and tunes cortical actin density. | 3.58 | 4.4E-50 | (Mayer & Bukau, 2005) |
| **16.** | ***timm23b*** | TIM23; core channel of the mitochondrial inner-membrane presequence translocase. | 2.19 | 6.7E-19 | (Demishtein-Zohary & Azem, 2017) |
| **17.** | ***alkbh5*** | m6A RNA demethylase; affects mRNA export and RNA metabolism. | 1.31 | 2.2E-60 | (Zheng et al., 2013) |
