## Supplementary Table for "From *Drosophila* to Zebrafish: Conserved Maternal Requirements and Vertebrate Innovations of vGAF/ThPOK"

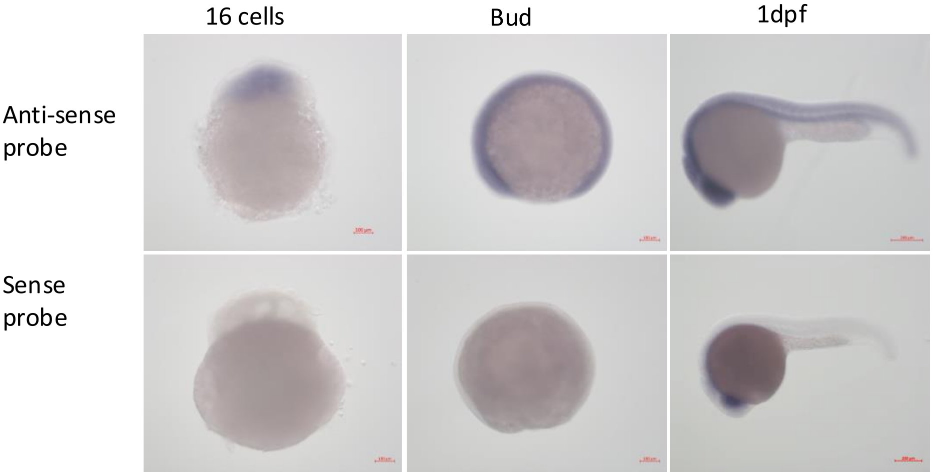


**Supplementary Figure 1: Spatiotemporal expression of vGAF during early zebrafish development.** RNA ISH for vGAF in WT embryos at the 16-cell stage, bud stage and 1 dpf, using an antisense probe (top row) or a sense control probe (bottom row).

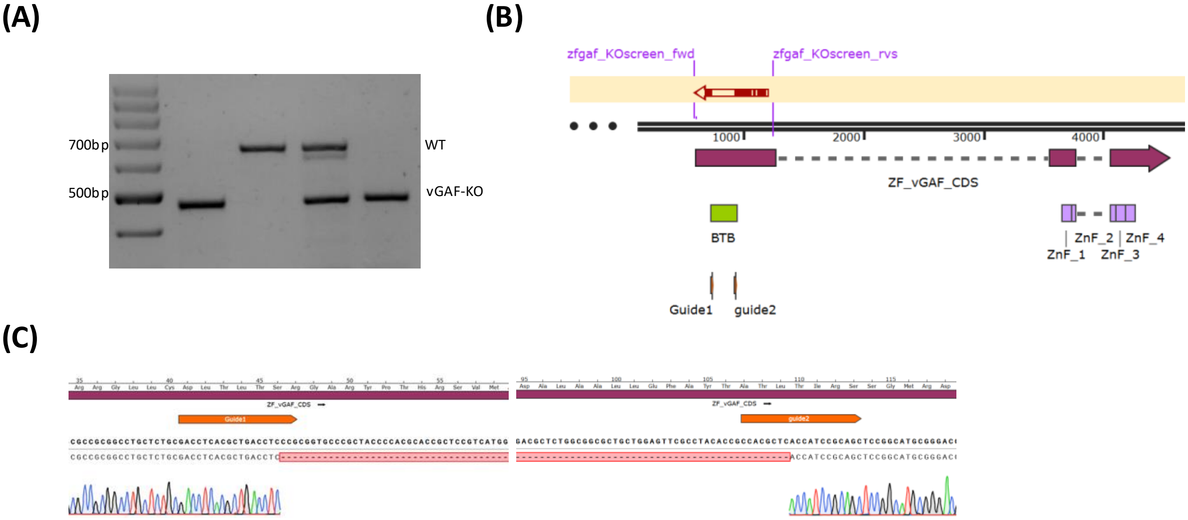


**Supplementary Figure 2: PCR-based genotyping of vGAF knockout fish**

(A) Representative agarose gel showing PCR products from the wild-type (WT) and knockout (KO) vGAF alleles in progeny of vGAF+/- parents. (B) Schematic of the vGAF deletion aligned to the WT vGAF sequence. The red arrow represents the sequenced region; the blank region within the arrow is the deletion. (C) Chromatogram of the vGAF KO allele; the red dashed box marks the deleted region.

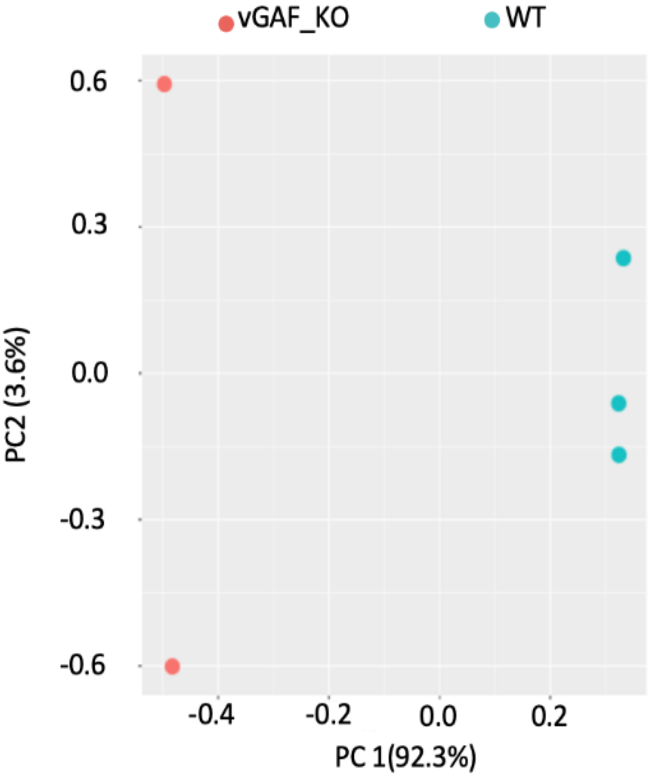


**Supplementary Figure 3: Principal component analysis of WT and vGAF-/- RNA-seq samples.** PCA of RNA-seq samples from wild-type (WT; n = 3) and vGAF knockout (vGAF_KO; n = 2) embryos. PC1 accounts for 92.3% of the total variance and separates the genotypes; PC2 accounts for 3.6%.

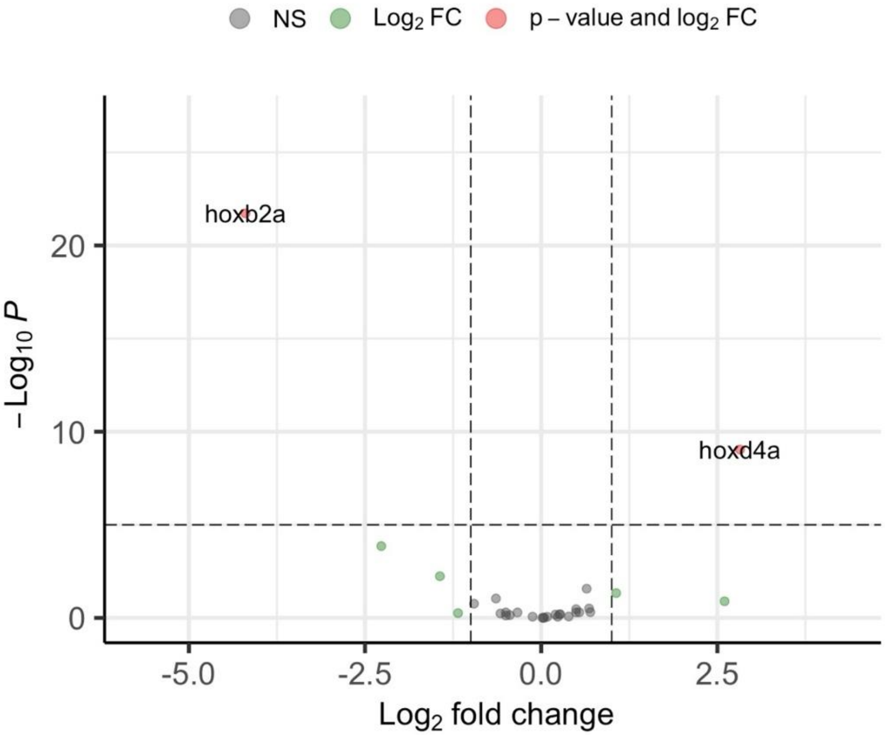


**Supplementary Figure 4: Expression of *hox* genes in vGAF-/- defective embryos.**
Expression of *hox* genes in defective vGAF-/- embryos versus 16-cell-stage WT embryos, from RNA-seq data. The x-axis shows $log_2$ fold change (vGAF-/- vs WT), and the y-axis shows $-log_{10}$ P value. Vertical dashed lines mark $log_2$ fold change = ±1, and the horizontal dashed line marks $-log_{10}$ P = 5. Each dot represents one gene: red, genes passing both thresholds; green, genes passing only the fold-change threshold; gray, non-significant genes.
